# Astaxanthin Rescues Redox Homeostasis and Autophagic Flux in Patient-derived Alzheimer’s Neuronal Models

**DOI:** 10.64898/2026.12.29.773338

**Authors:** Andrea Graziani, Giuseppe Caruso, Susan M. Lunte, Heather M. Wilkins, Russell H. Swerdlow, Carlo Barnaba

## Abstract

Alzheimer’s disease (AD) is characterized early on by bioenergetic deficits, oxidative and nitrosative stress, and stalled neuronal autophagy alongside canonical proteinopathies. Here we evaluated astaxanthin (Astx), a membrane-spanning keto-carotenoid, in two settings: all-trans retinoic acid (ATRA)-differentiated human SH-SY5Y neuron-like cells challenged with hydrogen peroxide (H_2_O_2_) or glutamate (Glu), and undifferentiated SH-SY5Y-derived lines comprising wild-type (WT) cells, mtDNA-depleted (ρ^0^) cells, and cytoplasmic hybrids (cybrids) carrying mitochondrial DNA (mtDNA) from AD or cognitively normal (CN) donors. Using targeted ion-pairing HPLC metabolomics and immunoblotting, we quantified adenylates, nicotinamide coenzymes, reduced glutathione (GSH), nitric oxide end-products (NO_x_), and autophagy initiation and flux markers. Across all models, cells showed GSH depletion, contraction of the adenylate pool, a reductive NAD^+^/NADH shift in the acute stress models, and elevated p-AMPK, p-ULK1, LC3-II, and p62, indicating autophagy initiation paired with a downstream clearance bottleneck. Astx (20 μM) improved viability, returned GSH and NO_x_ to control values, partially restored the ATP/ADP and NAD^+^/NADH ratios after H_2_O_2_ and fully after Glu, and reduced LC3-II and p62 while preserving upstream AMPK–ULK1 signaling in H_2_O_2_-treated cells and AD cybrids. Conversely, in respiration-deficient ρ^0^ cells, Astx lowered initiation markers and NO_x_ but failed to clear p62, indicating that restoring autophagic flux requires both redox protection and functional mitochondrial respiration to support lysosomal competence. Overall, these findings position Astx not merely as a free-radical scavenger, but as a bioenergetic and proteostatic modulator that can break the cycle between mitochondrial dysfunction and stalled autophagy in AD-relevant models.

## Introduction

Alzheimer’s disease (AD) represents the most prevalent neurodegenerative disorder and the leading cause of dementia in the elderly, currently affecting approximately 35 million people worldwide, a figure projected to exceed 70 million by 2030. ^1^ Etiologically, AD is classified into early-onset familial AD (FAD), characterized by autosomal dominant Mendelian inheritance accounting for ∼1% of cases, ^2–4^ and late-onset AD (LOAD), which exhibits a complex, multifactorial etiology. Both forms present with progressive cognitive decline, memory impairment, and behavioral disturbances, ^5–7^ while motor and sensory pathways remain largely intact until late stages. ^8^ Although amyloid-beta (Aβ) accumulation and hyperphosphorylated tau remain canonical pathological hallmarks, a paradigm shift highlights the central role of soluble Aβ oligomers (Aβ-O) over mature plaques. ^9^ Furthermore, alternative mechanistic models indicate that amyloidosis and tauopathy can arise independently alongside neuroinflammation, cerebrovascular dysfunction, ^10^ and endosomal pathway blockages, ^11,12^ emphasizing that AD pathology extends far beyond a singular proteinopathy. ^13,14^ Central to this non-amyloidogenic cascade are glutamate excitotoxicity, mitochondrial dysfunction, and oxidative stress (OS). Dysregulation of synaptic glutamate clearance, primarily driven by reduced expression or cleavage of the astroglial glutamate transporter EAAT2, causes excessive stimulation of postsynaptic NMDA and AMPA receptors. ^15^ The resulting intracellular Ca^2+^ overload activates lipolytic and proteolytic cascades, triggering apoptotic cell death. ^16^ Concurrently, mitochondrial dysfunction significantly impairs oxidative phosphorylation and bioenergetic efficiency independently of tissue oxygenation. ^17^ This energetic failure destabilizes mitochondrial membrane potential, opens the mitochondrial permeability transition pore (mPTP), and triggers cytochrome c-mediated apoptosis while driving excessive generation of reactive oxygen species (ROS). The resulting OS causes widespread lipid, protein, and DNA damage, a vulnerability further compounded by the age-related decline of endogenous antioxidant defenses. ^18^ Current pharmacotherapies, comprising acetylcholinesterase inhibitors (donepezil, galantamine, rivastigmine) and the NMDA receptor antagonist memantine, are purely symptomatic, offering transient cognitive stabilization without modifying underlying disease progression. ^19–21^ The clinical efficacy of these agents is constrained by limited blood–brain barrier (BBB) permeability, age-related synaptic membrane alterations, ^22^ and late-stage administration. ^23–25^ Moreover, clinical trials targeting Aβ clearance have repeatedly demonstrated plaque reduction without commensurate cognitive or functional recovery, ^26,27^ underscoring the urgent need for neuroprotective interventions targeting early bioenergetic and oxidative cascades. In this context, astaxanthin (Astx), a naturally occurring keto-carotenoid predominantly synthesized by the microalga *Haematococcus pluvialis* under stress conditions, ^28^ represents a compelling therapeutic candidate. Owing to its bipolar molecular structure, Astx spans the lipid bilayer, providing dual radical scavenging across both aqueous and lipophilic microenvironments. Beyond directly neutralizing ROS, Astx upregulates endogenous antioxidant and mitochondrial biogenesis pathways (Nrf2, SIRT1, PGC-1α) and suppresses pro-inflammatory signaling (NF-κB, JAK/STAT, MAPK). Crucially, due to its lipophilic properties, Astx crosses the BBB and accumulates in vulnerable central nervous system regions, including the cortex and hippocampus. Mitochondrial bioenergetics and OS are tightly coupled to a third process central to AD pathogenesis: autophagy. AMP-activated protein kinase (AMPK) senses energy stress and phosphorylates ULK1 to initiate autophagosome formation; ^29,30^ autophagy serves as the primary mechanism for clearing damaged mitochondria and aggregated proteins in post-mitotic neurons. Live-cell quantitative imaging has shown that autophagosome biogenesis is intrinsically inefficient and that AMPK not only switches autophagy on but also gates phagophore maturation and substrate selection depending on the metabolic insult, with shifts in the NAD^+^/NADH ratio occurring before changes in the adenylate pool. ^31–33^ In AD brain tissue and preclinical models, this pathway is activated yet unproductive: autophagosomes accumulate because lysosomal acidification and autophagosome-lysosome fusion fail, leading to the buildup of undegraded cargo and SQSTM1/p62. ^34,35^ Because lysosomal function itself depends on mitochondrial respiration, ^36^ oxidative damage, mitochondrial dysfunction, and stalled autophagic flux form a self-sustaining pathological loop; consequently, an intervention that buffers redox stress while preserving upstream AMPK-ULK1 signaling could relieve the downstream block rather than suppress autophagy. In this study, we investigated Astx’s neuroprotective potential to mitigate mitochondrial dysfunction, oxidative damage, and excitotoxicity across AD-relevant cellular models. In ATRA-differentiated SH-SY5Y cells exposed to H_2_O_2_ or Glu, and in undifferentiated cybrids carrying mtDNA from AD or CN donors, we quantified adenylate, nicotinamide, and glutathione pools by ion-pairing HPLC alongside the AMPK-ULK1-LC3-p62 axis by immunoblotting. All three paradigms converged on a shared signature: GSH depletion, a reductive shift toward NADH (in acute stress and ρ^0^ models), and autophagy that initiates without completing cargo degradation. Astx restored autophagic clearance without switching off AMPK–ULK1 in H_2_O_2_-treated cells and AD cybrids, even where the underlying mtDNA-driven adenylate deficit persisted, but failed to clear p62 in respiration-deficient ρ^0^ cells.

## Materials and Methods

### Chemicals

Astaxanthin (*≥*99% purity by HPLC), all-trans retinoic acid, L-glutamate, ethidium bromide, uridine, MTT (3-[4,5-dimethylthiazol-2-yl]-2,5-diphenyltetrazolium bromide), bovine serum albumin, Triton X-100, β-mercaptoethanol, and tetrabutylammonium hydroxide were purchased from Sigma-Aldrich (St. Louis, MO, USA). Hydrogen peroxide, sodium pyruvate, dimethyl sulfoxide, paraformaldehyde, KH_2_PO_4_, and HPLC-grade acetonitrile, methanol, and chloroform were purchased from Thermo Fisher Scientific (Waltham, MA, USA). Ultra-pure standards for HPLC quantification were from Sigma-Aldrich (St. Louis, MO, USA). DMEM/F-12 (#21331-020), L-glutamine (#25030-081) and penicillin-streptomycin (#15140-122) were from Gibco. Fetal bovine serum (#FB12999102) was purchased from Thermo Fisher Scientific (Waltham, MA, USA).

### Antibodies

Primary antibodies against LC3B/LC3-II (#3868), phospho-AMPKα (Thr172) (#2535) and phospho-ULK1 (Ser555) (#5869) were from Cell Signaling Technology (Danvers, MA, USA) and used at 1:1000. The antibody against SQSTM1/p62 (Abcam, Cambridge, UK; #ab56416) was used at 1:5000. HRP-conjugated anti-rabbit secondary antibody (Bio-Rad, Hercules, CA, USA; #1706515) was used at 1:2000. For immunofluorescence, anti-NeuN (Sigma-Aldrich #MAB377) was used at 1:500 and Alexa Fluor 555-conjugated anti-mouse secondary (Invitrogen #A-21422) at 1:1000, with Hoechst 33342 (Invitrogen #H3570) as nuclear counterstain.

### Cell culture

Human SH-SY5Y neuroblastoma cells were obtained from ATCC (CRL-2266™) and maintained in Dulbecco’s Modified Eagle’s Medium/Nutrient Mixture F-12 (DMEM/F-12) supplemented with 1% L-glutamine, 10% fetal bovine serum (FBS), and 1% penicillin-streptomycin at 37 °C in a humidified atmosphere of 95% air and 5% CO_2_. Cells were subcultured at a 1:2 ratio upon reaching 80-90% confluence.

### Generation of ρ^0^ and cybrid cell lines

Human subject participation was approved by the University of Kansas Medical Center Human Subjects Committee (IRB #11132). All subjects who donated mtDNA provided written informed consent; for participants with Alzheimer’s disease (AD), informed consent was additionally obtained from the subject’s study partner. Donors were members of the University of Kansas Alzheimer’s Disease Research Center (KU ADRC) clinical cohort, and AD or cognitively normal (CN) status was verified through longitudinal clinical and neuropsychological evaluation, with AD subjects meeting McKhann et al.’s criteria. ^37^ Mitochondrial DNA-depleted (ρ^0^) SH-SY5Y cells were generated through chronic exposure of parental SH-SY5Y cells to ethidium bromide, as previously described. ^38–40^ Cybrid lines were generated by transferring platelet mitochondria from AD or CN donors to ρ^0^ SH-SY5Y recipient cells by polyethylene glycol-mediated fusion, as previously described. ^41^ Fused cells were maintained under auxotrophic selection in medium lacking pyruvate and uridine for 6 weeks, which eliminates cells that have not repopulated their mtDNA from donor platelets. ^41^ Complete mtDNA depletion in ρ^0^ cells and donor mtDNA perpetuation in cybrid lines were verified prior to experimentation, and lines were maintained in standard growth medium supplemented with sodium pyruvate (110 *μ*g/mL) and uridine (50 *μ*g/mL). Unless otherwise stated, experiments in the WT, ρ^0^, CN, and AD lines were performed in undifferentiated, proliferating cultures; ATRA differentiation was applied only to parental SH-SY5Y cells for the H_2_O_2_ and glutamate experiments. For astaxanthin treatment, these lines were seeded as above and exposed for 6 h to 20 μM Astx or vehicle without an additional stressor.

### Differentiation of SH-SY5Y cells

SH-SY5Y cells were seeded at 2.3 × 10^6^ cells per T75 flask, allowed to attach overnight, and differentiated over 8 days in DMEM/F-12 supplemented with 1% L-glutamine, 1% penicillin-streptomycin, and 10 μM all-trans retinoic acid (ATRA), with gradual FBS reduction every 3-4 days to promote cell-cycle exit and neuronal differentiation.

### Astaxanthin preparation and treatment regimen

Astaxanthin was dissolved in DMSO to a 5 mM stock, aliquoted under nitrogen, and stored at *−*80 °C protected from light; aliquots were thawed once immediately before use. Working solutions were prepared by diluting the stock directly into pre-warmed culture medium to a final concentration of 20 μM, with a final vehicle concentration of 0.4% (v/v); vehicle-treated controls received the same final DMSO concentration. All treatments followed a sequential, post-stress rescue design rather than co-treatment. Cells were first exposed for 24 h to hydrogen peroxide (H_2_O_2_) or L-glutamate (Glu) in complete medium. The stressor-containing medium was then removed, cells were washed once with PBS, and fresh medium containing 20 μM Astx or an equivalent volume of vehicle was added for a further 6 h before harvest. Stressor concentrations were 0-20 μM H_2_O_2_ and 40-100 mM Glu for viability assays; 5 and 10 μM H_2_O_2_ and 70 and 100 mM Glu for HPLC; and 20 μM H_2_O_2_ and 100 mM Glu for immunoblotting. All treatments were performed in the dark to limit carotenoid photodegradation.

### Determination of cell morphology

Undifferentiated negative controls were maintained in standard growth medium, whereas differentiating cultures received 10 μM ATRA with progressively reduced serum. Morphological progression was monitored daily using a Nikon Eclipse TS2 inverted phase-contrast microscope, and neurite lengths (μm) were quantified using NIS-Elements D analysis software.

### Immunofluorescence assay and analysis

Following 8 days of differentiation, cells were seeded onto microscope slides, fixed with 4% paraformaldehyde for 10 min at room temperature, and washed three times with PBS. Cells were permeabilized and blocked in PBS containing 5% bovine serum albumin (BSA), 5% FBS, and 0.4% Triton X-100 for 30 min, then incubated overnight at 4 °C in a humidified chamber with anti-NeuN (Sigma-Aldrich #MAB377) (1:500 dilution in PBS containing 1% BSA, 5% FBS, and 0.2% Triton X-100). After three PBS washes, slides were incubated for 1h at room temperature in the dark with Alexa Fluor 555-conjugated anti-mouse secondary antibody (Invitrogen #A-21422) (diluted 1:1000 in 0.25% BSA, 5% FBS, and 0.1% Triton X-100), washed three times with PBS containing 0.05% Triton X-100, counterstained with Hoechst (Invitrogen #H3570), washed in PBS, and mounted with FluorSave medium. Fluorescence images were acquired on a Nikon Eclipse Ci microscope and analyzed using NIS-Elements D and CellProfiler.

### Cell viability assay

Cell viability was assessed using the MTT (3-[4,5-dimethylthiazol-2-yl]-2,5-diphenyltetrazolium bromide) reduction assay. ^42^ One day before the experiment, neuron-like cells were seeded in 96-well plates (1 × 10^5^ cells/well) in complete differentiation medium and incubated for 24 h to acclimatize. Cells were exposed for 24 h to H_2_O_2_ or Glu; subsequently, the stressor-containing medium was removed and replaced with fresh medium containing 20 *μ*M astaxanthin (Astx) or vehicle for an additional 6 h. After treatment, culture medium was aspirated and replaced with MTT solution (0.5 mg/mL final concentration in PBS) for 2 h at 37 ^°^C. Formazan crystals were solubilized in DMSO for 30 min, and absorbance was measured at 569 nm using a BioTek Epoch 2 Microplate Spectrophotometer (Agilent Technologies, Santa Clara, CA, USA). Values were normalized to untreated differentiated controls and expressed as a percentage of control viability across at least three independent experiments.

### Sample processing for metabolomic analysis

ATRA-differentiated SH-SY5Y cells were seeded into 6-well plates (1 × 10^6^ cells/well) and acclimatized for 24 h. Cells were challenged for 24h with H_2_O_2_ or Glu, after which the stimulus-containing medium was removed and replaced with fresh medium containing 20*μ*M Astx or vehicle for 6h. Following treatments, cells were harvested by trypsinization, washed extensively with ice-cold PBS (pH 7.4), and centrifuged at 250 × g (1270 rpm) for 3 min at 4 °C to remove residual medium. Intracellular metabolites were extracted according to our established protocol. ^43^ Briefly, cell pellets were deproteinized with ice-cold precipitating solution consisting of 75% HPLC-grade acetonitrile (CH_3_CN) and 25% 10 mM KH_2_PO_4_ buffer (pH 7.4), vortexed vigorously for 30 s, and centrifuged at 16,000 × g (13,000 rpm) at 4°C. Protein-free supernatants were washed twice with chloroform to remove organic solvent, and the upper aqueous phase was injected directly into the HPLC system.

### High-performance liquid chromatography analysis

Low-molecular-weight metabolites related to energy metabolism, mitochondrial function, and oxidative/nitrosative stress were separated and quantified simultaneously using an ion-pairing HPLC method established in our laboratories. ^43,44^ Chromatographic separation was achieved on a Phenomenex C-18 column (250 × 4.6 mm, 5 μm particle size) equipped with a guard column (Thermo Fisher Scientific) maintained at 10 °C at a flow rate of 1 mL/min. A binary step gradient was generated using Buffer A (15 mM tetrabutylammonium hydroxide, 10 mM KH_2_PO_4_, 0.5% methanol, pH 7.00) and Buffer B (15 mM tetrabutylammonium hydroxide, 80 mM KH_2_PO_4_, 20% methanol, pH 5.50). Detection was performed using an SPD-M20A photodiode array detector (Shimadzu Corporation, Kyoto, Japan; 10 mm optical path-length flow cell, 10 *μ*L cell volume, spectral acquisition 190-400 nm), and data were acquired and processed using LabSolutions software (Shimadzu). Measured analytes included high-energy phosphates (ATP and ADP), both oxidized and reduced nicotinic coenzymes (NAD^+^ and NADH), reduced glutathione (GSH), nitrite and nitrate. Most compounds were quantified at 260 nm, whereas GSH, NO_2_^-^, and NO_3_^-^ were quantified at 206 nm against ultrapure external standards. Total cellular protein was determined by the Bradford method, and metabolite levels were normalized to protein content (nmol/mg protein).

### Western blot

Cells were lysed and diluted 1:1 in 2× Laemmli sample buffer (65.8 mM Tris-HCl, pH 6.8, 2.1% SDS, 26.3% [w/v] glycerol, 0.01% bromophenol blue) supplemented with β-mercaptoethanol and denatured at 95 °C for 5 min. Proteins were resolved on 4–20% TGX Stain-Free polyacrylamide gels (Bio-Rad), and total protein loading was imaged on an Azure 400 imaging system (Azure Biosystems; 45s UV activation). Proteins were transferred onto Immun-Blot PVDF membranes using a Trans-Blot Turbo semi-dry transfer system (Bio-Rad), blocked with 3% BSA in PBS containing 0.05% Tween-20 (PBST), and incubated overnight at 4 °C with primary antibodies against LC3B/LC3-II, p-AMPK(Thr172), SQSTM1/p62, and p-ULK1(Ser555). Membranes were washed three times (10 min each) in PBST, incubated with HRP-conjugated anti-rabbit secondary antibody for 1 h at room temperature, washed again, and visualized using Clarity Western ECL Substrate (Bio-Rad) on an Azure 400 system. Band intensities were normalized to stain-free total protein loading.

### Statistical analyses

Data are presented as mean ± SD with individual data points shown. HPLC metabolite concentrations were log_10_-transformed, and Western blot densitometry values (fold change vs. control, normalized to stain-free total protein) were log_2_-transformed prior to statistical testing. Stressor dose-response experiments were analyzed by two-way ANOVA (stressor concentration × Astx) with planned Welch’s t contrasts comparing each stressor concentration against untreated vehicle control (#) and Astx versus vehicle at each concentration (*). Baseline differences across cell lines were evaluated by Welch’s one-way ANOVA with Games–Howell post hoc tests (planned comparisons: ρ^0^ vs. WT; AD vs. CN), while Astx effects across lines were tested by two-way ANOVA (line × Astx) with planned Welch’s t-tests within each line. SH-SY5Y immunoblots were analyzed by one-sample t-tests on log_2_ fold changes versus control and Welch’s t-tests for stressor ± Astx. Neurite length (ATRA × day, log-transformed) and cell viability (stressor × Astx) were analyzed by two-way ANOVA. Planned contrasts were Holm-adjusted within each readout; adjusted p < 0.05 was considered statistically significant (*/# p < 0.05, **/## p < 0.01, ***/### p < 0.001, ****/#### p < 0.0001). Analyses were conducted in OriginPro (OriginLab).

## Results

### SH-SY5Y differentiation and viability

Initial experiments focused on establishing a reproducible protocol to differentiate human SH-SY5Y neuroblastoma cells into mature, neuron-like cells before evaluating the possible protective effects of Astx against oxidative stress or excitotoxicity (**Figure 1**).

**Fig. 1.**
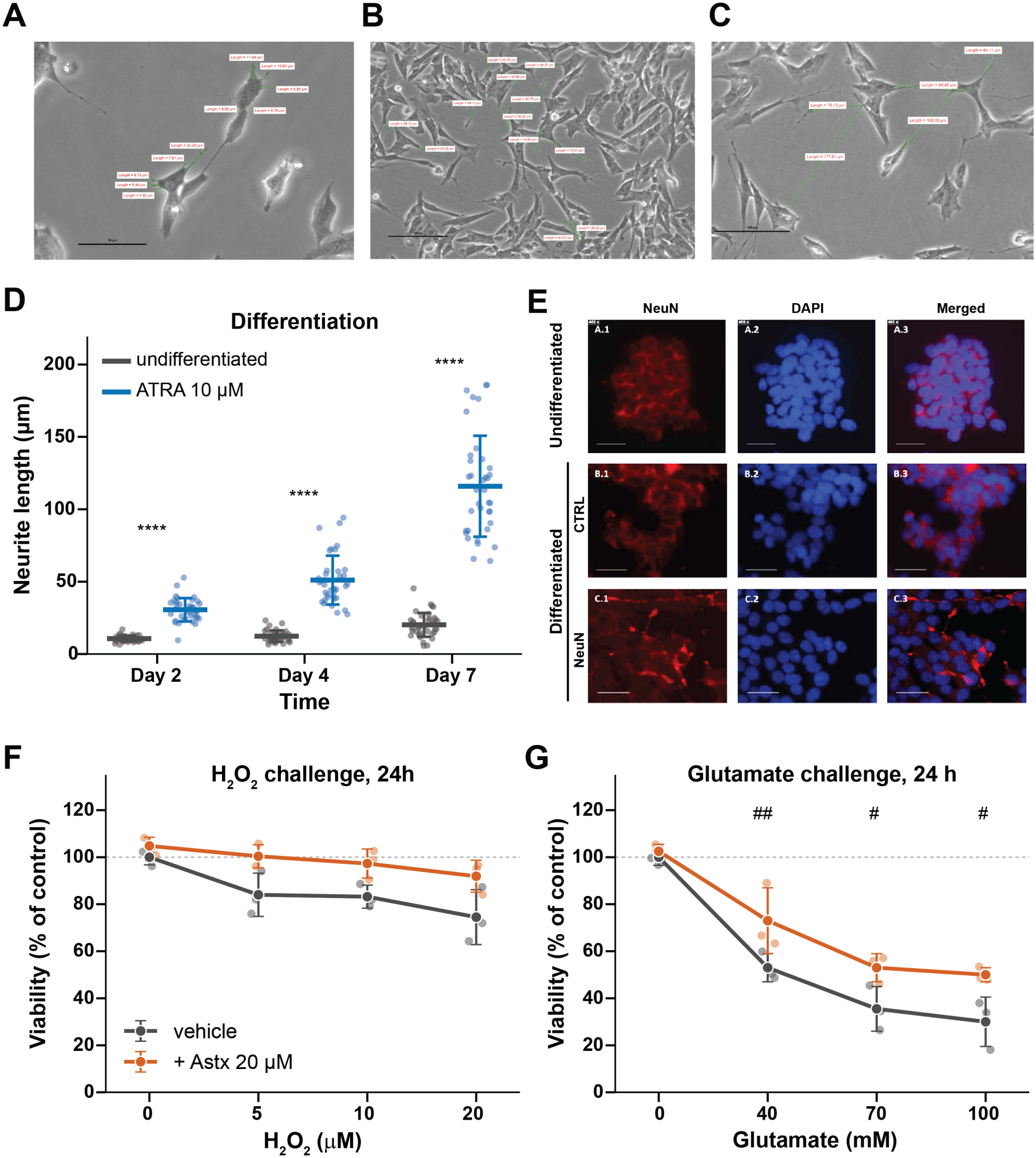
Differentiation of SH-SY5Y cells and effect of astaxanthin on viability under oxidative and excitotoxic stress. (A–C) Representative phase-contrast microscopy images of cells showing morphological changes and neurite outgrowth measurements at day 2 (A), day 4 (B) and day 7 (C). Scale bars are included. (D) Quantitative analysis of neurite length comparing undifferentiated cells (gray) with cells differentiated using ATRA (10 *μ*M) (blue) at Day 2, Day 4, and Day 7. Data are represented as individual data points with mean ±SD (∗ ∗ ∗ ∗ *p* < 0.0001 vs. undifferentiated). (E) Immunofluorescence staining for the neuronal marker NeuN and Hoechst for nuclear counterstaining with merged images in undifferentiated, differentiated control (CTRL), and NeuN-positive differentiated cells. Scale bars are shown for each panel. (F) Cell viability (% of control) after a 24-h H_2_O_2_ challenge (0-20 μM) followed by 6 h with 20 μM Astx or vehicle. (G) Cell viability (% of control) after a 24-h glutamate challenge (0–100 mM) followed by 6 h with 20 μM Astx or vehicle. Data in (D) are 37 neurites per condition; (F, G) n = 3 independent experiments. Hashes denote stressor vs. untreated control (#p < 0.05, ##p < 0.01); the astaxanthin effect is reported as the two-way ANOVA main effect, so no pairwise symbols are shown.

Cells were treated with 10 μM ATRA alongside gradual FBS deprivation over 8 days to induce G0 cell-cycle arrest and neuritogenesis. Phase-contrast microscopy revealed a progressive morphological shift: undifferentiated SH-SY5Y cells grew in dense clusters with flattened, epithelial-like somas and short projections, whereas ATRA-differentiated cells dispersed evenly, adopted triangular or stellate somas, and formed an interconnected network of elongated, branched neurites by Day 7 (**Figure 1A-C**). Maintaining optimal nutrient availability throughout serum withdrawal proved critical, as excessive nutrient deprivation caused cell-body rounding, neurite retraction, and cellular aggregation. Quantitative morphometric analysis confirmed this phenotypic shift, defining differentiated cells as those with neurites longer than the cell body (greater than 50μm). Average neurite length increased steadily in ATRA-treated cultures compared with undifferentiated controls across all measured time points, rising from 29.7 *μ*m vs. 9.9 *μ*m on Day 2, to 53.8 *μ*m vs. 11.5 *μ*m on Day 4, and reaching 108.8 *μ*m vs. 21.4 *μ*m on Day 7 (*p* < 0.0001), the latter reflecting extensive process elongation (**Figure 1D**). To confirm acquisition of a post-mitotic neuronal phenotype at the molecular level, we performed immunofluorescence staining for neuronal nuclei (NeuN) alongside Hoechst nuclear counterstaining. While undifferentiated SH-SY5Y aggregates showed only weak, basal NeuN signal, cells differentiated for 8 days with 10 μM ATRA displayed robust perinuclear and nuclear NeuN fluorescence well above negative-control background autofluorescence, confirming successful neuronal differentiation (**Figure 1E**). Using differentiated SH-SY5Y cells, we next performed MTT cell viability assays over 24 h to characterize the cytotoxicity of H_2_O_2_ and glutamate (Glu) and identify an optimal, non-toxic neuroprotective concentration of Astx. Exposure to 5 and 10 μM H_2_O_2_ reduced cell viability to 84.8% and 84.2% of untreated controls, respectively, whereas 20 μM H_2_O_2_ caused a more pronounced decline to 75%. Astx alone (20 μM) did not negatively influence cell viability (**Figure 1F**). Across H_2_O_2_ concentrations, Astx treatment increased viability (Astx main effect p < 0.001), to 101%, 98%, and 93% of control at 5, 10, and 20 μM H_2_O_2_, respectively. Because 10 μM Astx yielded only modest protection (data not shown), we selected 20 μM Astx as the optimal concentration, while 5 and 10 μM H_2_O_2_ were chosen for subsequent metabolomic analyses. To model glutamate excitotoxicity – a key pathophysiological driver in AD, where physiological brain glutamate ranges from 5 to 15 mmol/kg tissue – differentiated SH-SY5Y cells were exposed for 24 h to supraphysiological Glu concentrations (40, 70, and 100 mM), followed by 20 μM Astx or vehicle for 6 h. Glu induced a robust, concentration-dependent loss of viability, dropping to 53.03% at 40 mM, 36% at 70 mM, and 31% at 100 mM compared with untreated controls (**Figure 1G**). Astx treatment attenuated glutamate toxicity (Astx main effect p < 0.001), raising viability to 73%, 54%, and 50% at 40, 70, and 100 mM Glu, respectively. Together, these results allowed us to select the different concentrations of both stimuli to be used to treat the differentiated SH-SY5Y cells and established 20 μM Astx as an a possible neuroprotective concentration against both oxidative and excitotoxic insults.

### Metabolomic analysis of SH-SY5Y under oxidative and excitotoxic stress

To test Astx’s effects against H_2_O_2_-mediated oxidative cytotoxic damage, we performed targeted ion-pairing HPLC metabolomics to quantify intracellular low-molecular-weight polar compounds, including water-soluble antioxidants, biomarkers of oxidative/nitrosative stress, and compounds related to energy metabolism and mitochondrial function, in differentiated SH-SY5Y cells under different experimental conditions (**Figure 2A-B**).

**Fig. 2.**
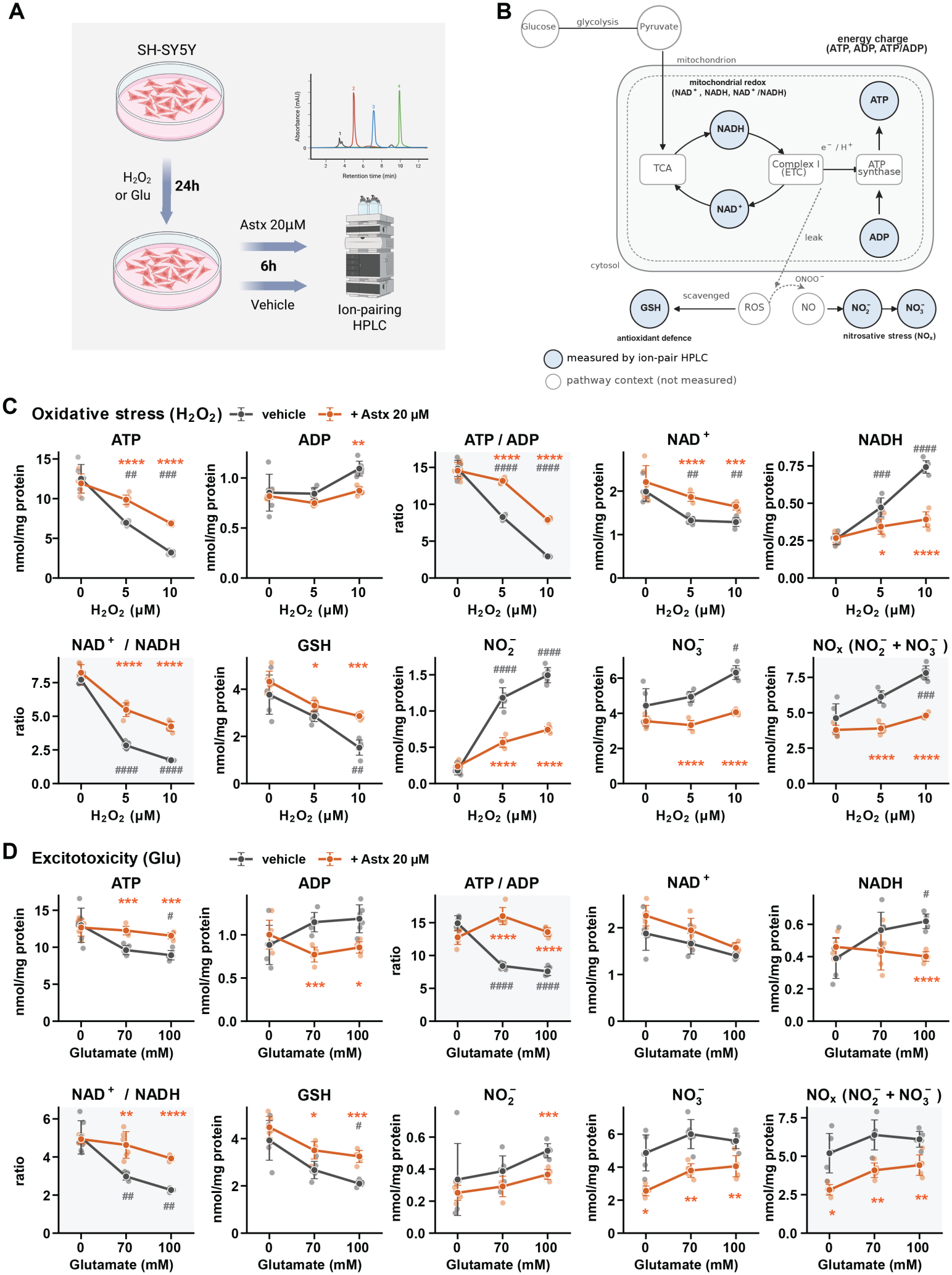
Targeted ion-pairing HPLC metabolomics of differentiated SH-SY5Y cells challenged with H_2_O_2_ or glutamate and treated with astaxanthin. (A) Experimental workflow showing differentiated SH-SY5Y cells challenged for 24 h with H_2_O_2_ or Glu followed by 6 h treatment with 20 μM Astx or vehicle and ion-pairing HPLC analysis. (B) Schematic overview of glycolysis, mitochondrial TCA/ETC bioenergetics, redox couples (NAD^+^/NADH), GSH antioxidant defense, and NO_x_ nitrosative pathways (blue nodes indicate metabolites measured by ion-pairing HPLC; white nodes indicate pathway context). (C) Intracellular levels of ATP, ADP, ATP/ADP ratio, NAD^+^, NADH, NAD^+^/NADH ratio, GSH, NO_2_^-^, NO_3_^-^, and NO_x_ (NO_2_^-^ + NO_3_^-^) in cells treated with H_2_O_2_ (5 or 10 μM) with vehicle or 20 μM Astx. (D) Corresponding metabolomic profiles in cells exposed to glutamate (70 or 100 mM) with vehicle or 20 μM Astx. Data are mean ± SD of n = 6 independent cultures, analyzed on log_10_-transformed values by two-way ANOVA (stressor × Astx) with Holm-adjusted Welch’s *t* contrasts; # stressor vs. untreated control, * Astx vs. vehicle at the same stressor concentration (one symbol p < 0.05, two p < 0.01, three p < 0.001, four p < 0.0001).

Because MTT results showed cytotoxic damage from exposure to 5 and 10 μM H_2_O_2_ and mitigation of that effect after treatment with 20 μM Astx in neuron-like cells, we tested whether intracellular compound concentrations reflected the same protective trends. As shown in **Figure 2C**, increasing H_2_O_2_ concentrations induced oxidative and nitrosative stress in SH-SY5Y cells in a dose-dependent manner. Exposure to 10 μM H_2_O_2_ significantly depleted GSH levels, one of the most abundant and powerful water-soluble intracellular antioxidants. Specifically, intracellular GSH concentration decreased by 22% and 53% in cells exposed to 5 and 10 μM H_2_O_2_, respectively. Consistent with oxidative stress, exposure to 5 and 10 μM H_2_O_2_ induced overproduction of the stable end-products of NO metabolism, nitrites (NO_2_^-^) and nitrates (NO_3_^-^), indicating that H_2_O_2_ exposure generates nitrosative stress. After exposure to both H_2_O_2_ concentrations tested, NO_2_^-^ concentration increased dramatically compared with control values, and intracellular NO_3_^-^ levels showed a similar trend, although the increase was less pronounced. As also reported in **Figure 2C**, treatment with 20 μM Astx demonstrated significant antioxidant and antinitrosative properties in mitigating H_2_O_2_-induced stress. In unstressed cells, 20 μM Astx did not significantly change GSH, NO_2_^-^, or NO_3_^-^. In H_2_O_2_-exposed cells, Astx returned GSH, NO_3_^-^, and NO_x_ to control values at both concentrations, whereas NO_2_^-^, although reduced relative to H_2_O_2_ alone, remained ∼3-fold above control. Oxidative and nitrosative stress conditions are closely intertwined with mitochondrial dysfunction, as damaged mitochondria are both major sources of ROS/RNS and sites of impaired energy production. To evaluate mitochondrial bioenergetics following exposure to 5 and 10 μM H_2_O_2_, we quantified intracellular ATP, ADP, and the ATP/ADP ratio as an index of mitochondrial phosphorylating capacity. While intracellular ADP levels did not change significantly after 5 μM H_2_O_2_ and showed modest variation at 10 μM H_2_O_2_, ATP dropped dramatically by 40% and 64% in cells exposed to 5 and 10 μM H_2_O_2_, respectively. Accordingly, the ATP/ADP ratio fell sharply at both H_2_O_2_ concentrations, confirming severe impairment of mitochondrial oxidative phosphorylation. Under basal conditions, 20 μM Astx did not alter ATP or ADP, indicating preserved bioenergetic homeostasis. In H_2_O_2_-challenged cells, Astx increased intracellular ATP by 28% and 75% at 5 and 10 μM H_2_O_2_, respectively, and lowered ADP, significantly counteracting the H_2_O_2_-induced decrease in ATP/ADP; however, ATP and ATP/ADP remained below control at both concentrations. To further assess mitochondrial electron transport chain (ETC) function under H_2_O_2_ challenge, we measured oxidized (NAD^+^) and reduced (NADH) nicotinamide adenine dinucleotide coenzymes and their NAD^+^/NADH ratio (**Figure 2C**). Exposure to 5 and 10 μM H_2_O_2_ significantly depleted NAD^+^ and elevated NADH, causing a marked reduction in the NAD^+^/NADH ratio. This shift reflects impaired NADH oxidation by the mitochondrial ETC and a compensatory upregulation of glycolysis to sustain ATP generation during mitochondrial dysfunction. Treatment with 20 μM Astx increased NAD^+^, reduced NADH accumulation, and raised the NAD^+^/NADH ratio relative to H_2_O_2_-treated cells, although NADH and the ratio did not return to control values, indicating partial rescue of mitochondrial redox state. We next evaluated oxidative/nitrosative stress and mitochondrial bioenergetics in differentiated SH-SY5Y cells challenged with 70 or 100 mM Glu and subsequently treated with 20 μM Astx or vehicle (**Figure 2D**). Exposure to 70 and 100 mM Glu triggered significant oxidative stress, depleting intracellular GSH by 29% and 43%, respectively. Glu did not significantly alter NO_2_^-^, NO_3_^-^, or their sum. Astx almost restored GSH to control levels at both Glu concentrations and lowered NO_2_^-^ (at 100 mM), NO_3_^-^, and NO_x_ below the corresponding vehicle values; Astx alone also lowered NO_3_^-^ and the NO_2_^-^ + NO_3_^-^ sum by ∼45% in untreated cells. Finally, we examined energy metabolism and nicotinamide coenzymes under Glu excitotoxicity (**Figure 2D**). Glu reduced intracellular ATP by 25% and 30% at 70 and 100 mM without significantly changing ADP, while the ATP/ADP ratio fell by 44% and 49%. Changes in NAD^+^ and NADH considered individually were not significant, but their ratio (NAD^+^/NADH) decreased by 40% and 54%, indicating mitochondrial dysfunction and a compensatory glycolytic shift (**Figure 2D**). In Glu-challenged cells, Astx raised ATP by ∼30% and lowered ADP by ∼30% relative to Glu alone, while Astx-treated cells did not differ from untreated controls for any of the metabolites considered. For the autophagy experiments we used the concentrations producing the largest viability loss in each paradigm (20 μM H_2_O_2_ and 100 mM Glu).

### Analysis of autophagy markers

As previously highlighted, metabolomic analysis has provided significant data on Astx’s impact in mitigating oxidative stress and restoring mitochondrial function. Although these measurements provide a detailed view of small-molecule biochemical alterations, it is essential to complement these findings with direct examination of the proteins involved in cellular response processes. Autophagy, a critical mechanism of intracellular recycling, is closely linked to mitochondrial health and stress response. Therefore, to confirm at the molecular level that Astx influences cellular degradation and recycling mechanisms, we quantified the expression of key autophagy signaling and flux proteins – p-ULK1(S555), p-AMPK(T172), p62, and LC3-II – normalized to stain-free total protein loading in differentiated SH-SY5Y cells challenged for 24 h with 20 μM H_2_O_2_ (**Figure 3A-B**) or 100 mM Glu (**Figure 3C-D**) and then treated for 6 h with 20 μM Astx or vehicle.

**Fig. 3.**
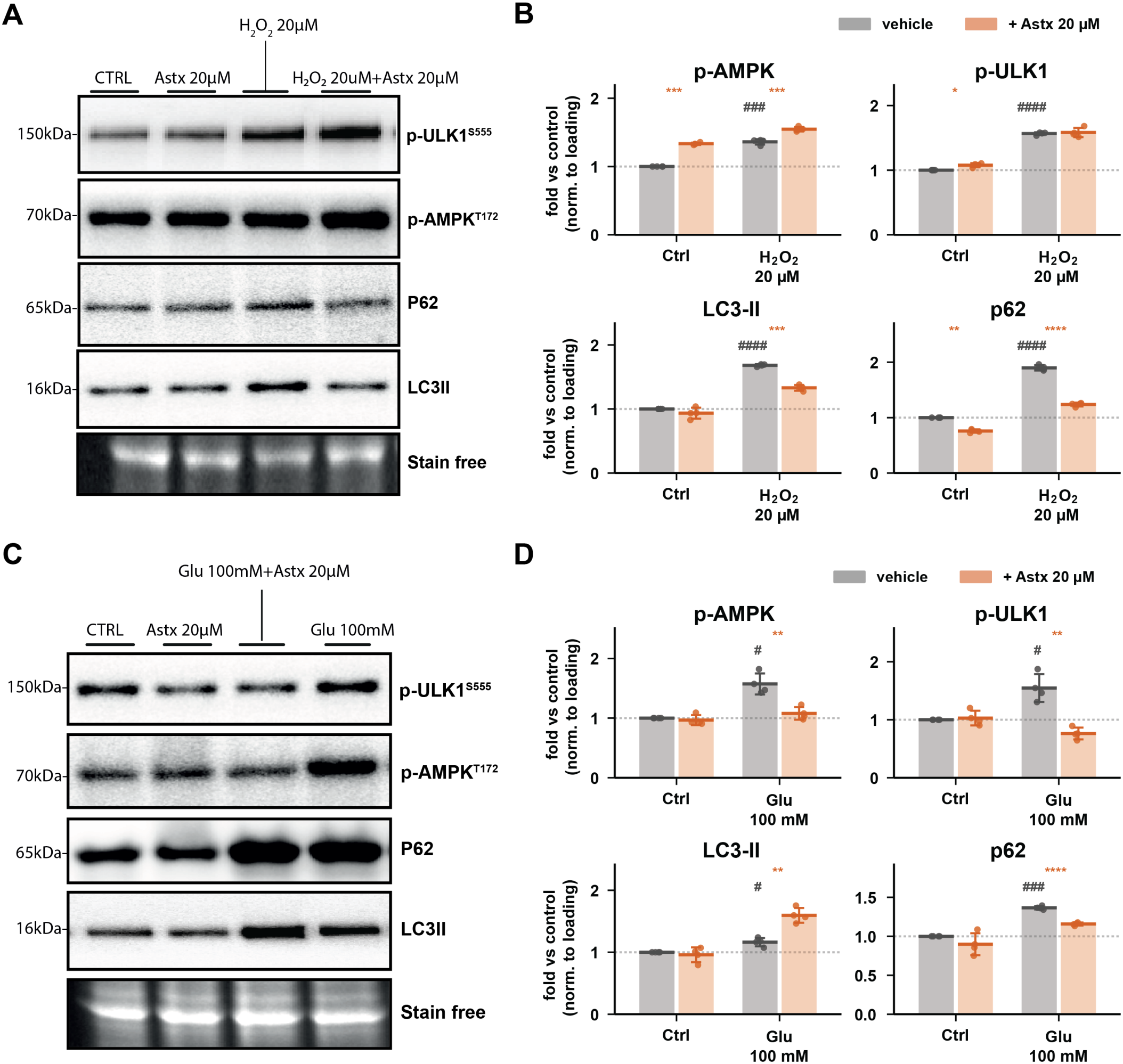
Autophagy initiation and flux markers in differentiated SH-SY5Y cells challenged with H_2_ O_2_ or glutamate and treated with astaxanthin. (A) Representative immunoblots and stain-free loading control for p-ULK1(S555), p-AMPK(T172), p62, and LC3-II in control (untreated) and in cells treated for 24 h with 20 μM H_2_ O_2_, then 6 h with 20 μM Astx or vehicle. (B) Densitometric quantification (fold vs. control, normalized to stain-free loading) corresponding to the H_2_ O_2_ experiments. (C) Representative immunoblots and stain-free loading control for p-ULK1(S555), p-AMPK(T172), p62, and LC3-II in control and in cells treated for 24 h with 100 mM Glu, then 6 h with 20 μM Astx or vehicle. (D) Densitometric quantification (fold vs. control, normalized to stain-free loading) corresponding to the Glu experiments. Densitometry is expressed as fold vs. vehicle control after normalization to stain-free total protein; mean ± SD of n = 4 independent experiments, analyzed on log_2_ -transformed values by one-sample *t* -test vs. control (#) and Welch’s *t* -test for stressor + Astx vs. stressor alone (*), Holm-adjusted within each target (one symbol p < 0.05, two p < 0.01, three p < 0.001, four p < 0.0001).

Read together, these markers distinguish initiation from completion of flux: AMPK phosphorylated at T172 activates ULK1 at S555 to initiate autophagosome formation; LC3-II, the lipidated form of LC3, reports autophagosome abundance; and p62/SQSTM1, a cargo adapter degraded with its cargo, accumulates when downstream degradation is blocked. ^30,32^ As shown in **Figure 3A-B**, treatment with 20 μM H_2_O_2_ triggered significant autophagic activation, as evidenced by increased levels of p-AMPK(T172), p-ULK1(S555), and LC3-II compared with vehicle-treated control cells. However, this activation did not lead to productive clearance, as p62 also increased robustly. This concurrent rise in LC3-II and p62 indicates that despite autophagosome initiation and accumulation, a downstream step is impaired, preventing efficient clearance of protein aggregates and damaged organelles. When H_2_O_2_-exposed cells were subsequently treated with 20 μM Astx, p-AMPK(T172) and p-ULK1(S555) remained elevated relative to control, while LC3-II and p62 levels decreased significantly compared with H_2_O_2_ alone (**Figure 3A-B**). This pattern indicates that Astx does not suppress upstream AMPK-ULK1 initiation under H_2_O_2_ stress but rather alleviates downstream cargo/p62 accumulation and promotes completion of autophagic degradation. As shown in **Figure 3C-D**, the cellular response to 100 mM Glu also increased both p-AMPK(T172) and p-ULK1(S555), accompanied by elevated LC3-II and p62 levels relative to vehicle controls. Despite upstream activation of the AMPK-ULK1 axis, p62 accumulation signals a downstream bottleneck or impairment in autophagic degradation. Treating Glu-exposed cells with 20 μM Astx for 6 h substantially shifted this profile: p-AMPK(T172), p-ULK1(S555), and p62 levels decreased compared with glutamate alone, while LC3-II increased further. Together, the reduction in p62 and increase in LC3-II indicate that Astx modulates autophagic dynamics during glutamate excitotoxicity, favoring autophagosome formation and resolving cargo accumulation.

### Metabolomic and autophagic analysis in SH-SY5Y cybrids for the study of mitochondrial disease models

To explore the key role of mitochondrial genetics in metabolic and autophagic alterations, we used SH-SY5Y cybrids and a ρ^0^ cell model to examine how mitochondrial DNA (mtDNA) origin influences bioenergetics, redox balance, and autophagy. Cybrids contain mtDNA transferred from patients with AD or CN, which we compared with wild-type (WT) cells and mtDNA-depleted (ρ^0^) cells. We performed these experiments in undifferentiated cultures so all four lines could be compared under identical conditions. We conducted an in-depth analysis on two complementary fronts: Western blot analysis of p-ULK1(S555), p-AMPK(T172), p62, and LC3-II after 6 h of 20 μM Astx or vehicle, and ion-pairing HPLC metabolomics to quantify intracellular energy, redox, and nitrosative stress metabolites. To determine autophagy signaling and flux, we performed Western blot analysis of p-AMPK(T172), p-ULK1(S555), LC3-II, and p62 in vehicle- and 20 μM Astx-treated WT, ρ^0^, CN, and AD cells (**Figure 4A-B**).

**Fig. 4.**
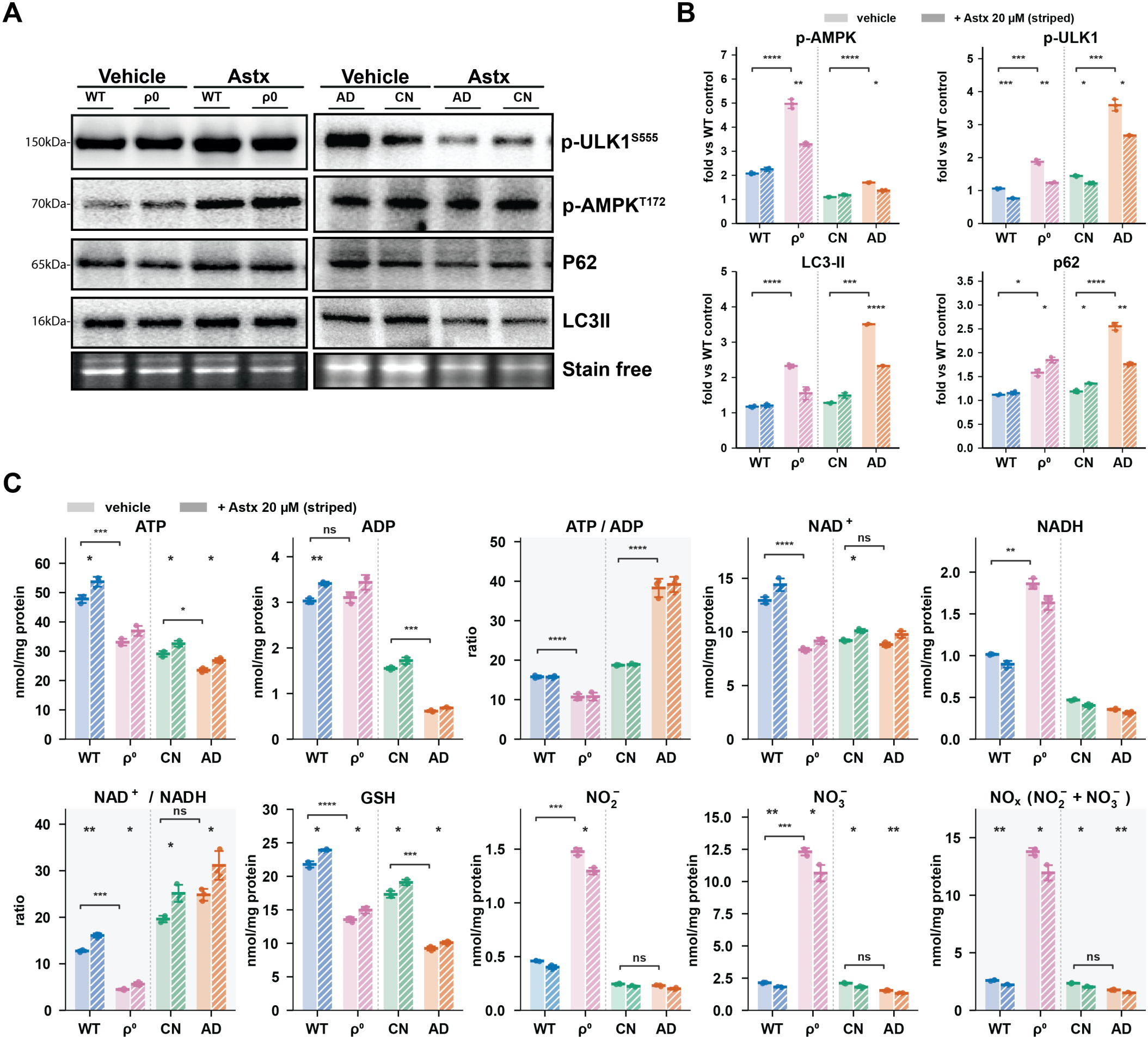
Autophagy markers and metabolite profiles in undifferentiated WT, ρ^0^, CN, and AD cells with or without astaxanthin. (A) Representative Western blots and stain-free loading controls for p-ULK1(S555), p-AMPK(T172), p62, and LC3-II in vehicle- and Astx-treated cells. (B) Densitometry as fold vs. WT vehicle after normalization to stain-free total protein; mean ± SD of n = 3, analyzed on log_2_ -transformed values by two-way ANOVA (cell line × Astx) with Welch’s *t* contrasts. (C) Ion-pairing HPLC measurements of ATP, ADP, ATP/ADP, NAD^+^, NADH, NAD^+^/NADH, GSH, NO_2_^-^, NO_3_^-^, and NO_x_; mean ± SD on log_10_ -transformed values, vehicle n = 6 (three independent experiments plus the three vehicle cultures of the Astx experiment), Astx n = 3; baseline comparisons by Welch’s one-way ANOVA with Games-Howell post-hoc test. In both panels, brackets denote baseline comparisons (ρ^0^ vs. WT, AD vs. CN) and asterisks above striped bars denote Astx vs. matched vehicle within each line; p values are Holm-adjusted within each target or metabolite (one symbol p < 0.05, two p < 0.01, three p < 0.001, four p < 0.0001; ns, not significant).

**Fig. 5.**
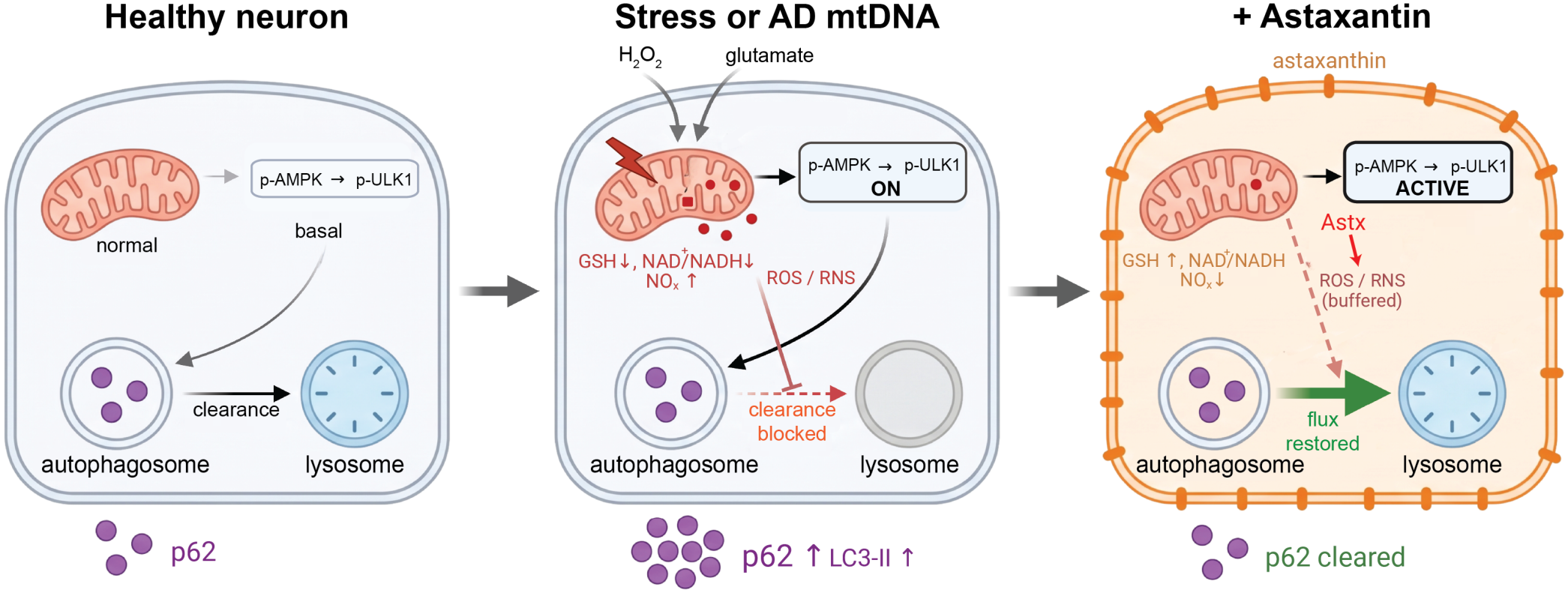
Redox control of autophagic clearance in stressed and AD-mtDNA neurons. In healthy neurons, basal AMPK-ULK1 signaling drives autophagosome formation and lysosomal clearance of p62-bound cargo. H_2_ O_2_, glutamate, or AD mtDNA deplete GSH, shift the NAD^+^/NADH ratio, raise NO_x_, and activate AMPK–ULK1, but ROS/RNS impair clearance, so p62 and LC3-II accumulate. Astaxanthin buffers ROS/RNS and restores GSH and NAD^+^/NADH; clearance resumes and p62 is degraded while AMPK-ULK1 signaling remains active. LC3-II decreases after H2O2 and in AD cybrids but increases further after glutamate (Figure 3C-D); the model depicts the shared outcome, p62 clearance. In ρ0 cells, which lack respiration, astaxanthin produces the same redox shift but p62 is not cleared (Figure 4B).

In AD cells compared with CN controls, elevated p-AMPK(T172), p-ULK1(S555), LC3-II, and p62 levels were observed, indicating activation of energy/autophagy-initiation signaling accompanied by accumulation of autophagosome/cargo markers (LC3-II and p62), consistent with stalled or incomplete autophagic clearance. Treatment with 20 μM Astx reduced p-AMPK(T172), p-ULK1(S555), LC3-II, and p62 in AD cells, consistent with reduced cellular stress and reduced autophagic marker accumulation. Similarly, ρ^0^ cells displayed markedly elevated p-AMPK(T172), p-ULK1(S555), LC3-II, and p62 compared with WT cells. In ρ^0^ cells, 20 μM Astx reduced p-AMPK(T172), p-ULK1(S555), and LC3-II, but p62 did not decrease (**Figure 4B**). Astx therefore lowers initiation signaling in both backgrounds but restores cargo clearance only in cells with a functional respiratory chain. As shown in **Figure 4C**, metabolomic profiling revealed distinct bioenergetic and redox alterations across the four cell lines. In AD cybrids compared with CN controls, both ATP (-19%) and ADP (-60%) were lower, so that the ATP/ADP ratio roughly doubled. Because AMP was not quantified with this method, we cannot derive the adenylate energy charge, so we describe this pattern as a contraction of the measured adenylate pool rather than a change in phosphorylation capacity. Given the high bioenergetic demand of neurons, a chronic reduction in ATP availability of this magnitude is nonetheless expected to narrow the margin available to meet acute energy demands. Comparing ρ^0^ cells with WT cells revealed a different bioenergetic signature: ρ^0^ cells exhibited significantly lower ATP levels and a lower ATP/ADP ratio than WT cells, reflecting the absence of mtDNA-encoded ETC subunits and complete loss of oxidative phosphorylation, forcing cells to rely primarily on glycolysis for ATP production. Analysis of nicotinamide coenzymes further distinguished AD cybrids from ρ^0^ cells. In AD cybrids, NAD^+^, NADH, and the NAD^+^/NADH ratio did not differ from those in CN cells, indicating that the AD mtDNA lesion affects the adenylate and glutathione pools without the respiratory block seen in ρ^0^ cells. By contrast, ρ^0^ cells – lacking mtDNA and functional ETC – showed reduced NAD^+^, elevated NADH, and a marked drop in the NAD^+^/NADH ratio compared with WT cells, reflecting impaired NADH re-oxidation and a severe bioenergetic and redox block. Evaluation of GSH and nitric oxide metabolites (NO_2_^-^, NO_3_^-^, and their sum) in **Figure 4C** also highlighted marked differences between AD cybrids and ρ^0^ cells. AD cybrids showed a pronounced reduction in intracellular GSH compared with CN cells, indicating heightened vulnerability to oxidative stress and impaired antioxidant defense, whereas NO_2_^-^, NO_3_^-^ (and their sum) were unchanged. Conversely, ρ^0^ cells showed reduced GSH alongside a dramatic elevation in NO_2_^-^, NO_3_^-^, and, consequently, their sum compared with WT cells, indicating prominent nitrosative stress and RNS accumulation when mitochondrial respiration is impaired or absent. Astx produced a similar shift in every line (**Figure 4C**): GSH (+9-10%) and the NAD^+^/NADH ratio (+25-28%) increased, NO_3_^-^ and NO_x_ decreased, and ATP rose by 12-14% in WT, CN, and AD cells, with no line × Astx interaction for any metabolite (all p *≥* 0.6). In AD cybrids, Astx did not restore ADP or the ATP/ADP ratio; ADP (-56%) and GSH (-42%) remained below, and ATP/ADP (+109%) above, the CN values.

## Discussion

Despite decades of intensive research, no current therapy halts the progressive neurodegeneration of AD. In this study, we investigated Astx’s neuroprotective mechanisms across three complementary *in vitro* paradigms modeling key hallmarks of AD pathophysiology: exogenous oxidative stress (H_2_O_2_), glutamate excitotoxicity, and cytoplasmic hybrids (cybrids) harboring patient-derived AD mitochondrial DNA (mtDNA). Across all three models, SH-SY5Y-derived cells converged on a shared bioenergetic and proteostatic lesion characterized by GSH depletion, contraction of the adenylate pool, a reductive NAD^+^/NADH shift in the acute stress models, and stalled autophagic flux. Our metabolomic findings align with growing evidence that oxidative stress and mitochondrial bioenergetic failure form a self-reinforcing vicious cycle in early AD pathogenesis. ^45^ In all experiments, Astx was added after the insult had been applied and withdrawn (24 h stressor, then 6 h Astx), so the effects reported here reflect reversal of an established lesion rather than prevention of its development. Consistent with previous reports highlighting the potent free-radical scavenging and mitochondrial-preserving properties of xanthophyll carotenoids, ^46,47^ Astx buffered intracellular redox status under both insults: after H_2_O_2_ it returned GSH and NO_x_ to control values while the ATP/ADP and NAD^+^/NADH ratios recovered only partially, and after glutamate, it restored the entire metabolite profile. Viability, by contrast, recovered only partially at the highest glutamate concentrations, indicating that the metabolic state of surviving cells is restored even when a fraction of cells is lost to excitotoxic calcium overload. ^48^ Crucially, cybrids clarified both the nature of AD mitochondrial dysfunction and the mechanism of Astx. Consistent with the mitochondrial cascade hypothesis of AD, ^49^ patient-derived mtDNA induced a partial, chronic bioenergetic deficit and profound GSH vulnerability, whereas ρ^0^ cells exhibited a complete respiratory block with severe NADH accumulation and nitrosative stress. We note that the direction of the ATP/ADP ratio differs between the acute stress models, where it falls, and AD cybrids, where it rises because ADP decreases more than ATP.

Distinguishing a genuinely more energized pool from a contracted one requires AMP and the adenylate energy charge, which this method did not resolve; the elevated ratio in AD cybrids should therefore not be read as improved mitochondrial coupling. ^50^ Under H_2_O_2_, glutamate, and AD mtDNA, p-AMPK and p-ULK1 were elevated, LC3-II increased, and p62 accumulated: autophagy was initiated and autophagosomes formed, but cargo was not cleared. The same pattern is seen in AD brain and in PSEN1 and APP models, where defective lysosomal acidification and autophagosome-lysosome fusion lead to accumulation of undigested cargo in neurons. ^34,35^ Astx reversed it without suppressing the upstream signal. In H_2_O_2_-treated cells p-AMPK and p-ULK1 remained elevated while LC3-II and p62 decreased; in AD cybrids p62 and LC3-II returned toward CN levels with little change in p-AMPK. Reduced autophagosome formation would lower LC3-II while p62 accumulated; increased formation with intact degradation would raise LC3-II and lower p62; and increased formation with a downstream block would raise both. The concomitant decrease in LC3-II and p62, with intact initiation signaling, instead reflects restored clearance. Since Astx activates NRF2 and *SQSTM1*/p62 is an NRF2 target, transcriptional induction would tend to increase p62; the observed decrease therefore reflects degradation rather than reduced expression, although a bafilomycin A1 flux assay is required to quantify this. Lysosomal acidification and fusion are redox-sensitive steps: oxidative and nitrosative modification impairs v-ATPase activity, cathepsin maturation, and SNARE function, and lysosomal function depends on mitochondrial respiration. ^36,51,52^ The most parsimonious interpretation is that Astx, a membrane-spanning radical scavenger, protects these steps rather than acting directly on the autophagy machinery. Two observations support this hypothesis. In unstressed cells (our control), Astx alone increased p-AMPK and p-ULK1 and decreased p62, indicating mild pathway activation with improved clearance. In ρ^0^ cells, which lack respiration, Astx reduced the initiation markers, but p62 did not decrease: the redox shift that releases the block in AD cybrids has no effect where the lysosome cannot be reenergized. The autophagy block is thus reversible, while the metabolic lesion is not. This dissociation mirrors what we observed with metformin, where complex I inhibition was registered by the autophagy machinery as a shift in the NAD^+^/NADH ratio before any change in the adenylate pool, and where the ULK1 complex rather than ATP availability set the autophagic response. ^33^ In both cases the redox state of the cell, not its energy charge, is the layer that autophagy reads: Astx restored GSH and NAD^+^/NADH and flux followed, even though the adenylate deficit of AD cybrids persisted. Whether the role of AMPK in gating phagophore maturation and substrate selection ^31,33^ contributes to the glutamate response, in which Astx reduced p-AMPK and p-ULK1 but increased LC3-II, remains to be tested by live-cell flux measurements. Taken together, our data position Astx not merely as a passive free-radical scavenger, but as a possible bioenergetic and proteostatic modulator that can break the cycle between mitochondrial dysfunction and stalled autophagy in AD-relevant models. Future *in vivo* studies will be essential to determine whether these mechanisms translate into cognitive preservation and to define the therapeutic window before irreversible mitochondrial failure occurs.

## ACKNOWLEDGEMENTS

This work was supported by the National Institute of General Medical Sciences of the National Institutes of Health under award numbers R35GM156876 (to C.B.) and P30GM145499 (to S.M.L.), by the National Institute on Aging under award number P30 AG072973 (University of Kansas Alzheimer’s Disease Research Center), and by start-up funds from the University of Kansas and the University of Kansas Cancer Center to C.B. The content is solely the responsibility of the authors and does not necessarily represent the official views of the National Institutes of Health. We thank Dr. Barbara Tavazzi and Dr. Giacomo Lazzarino (UniCamillus – International University of Health Sciences, Rome, Italy) for supporting the preliminary cellular differentiation experiments.

## AUTHOR CONTRIBUTIONS

Andrea Graziani: *Data curation, Formal analysis, Investigation, Methodology, Writing – original draft, Writing – review & editing*. Giuseppe Caruso: *Writing – review & editing*. Susan M. Lunte: *Funding acquisition, Methodology, Supervision, Writing – review & editing*. Heather M. Wilkins: *Funding acquisition, Methodology, Writing – review & editing*. Russell H. Swerdlow: *Funding acquisition, Methodology, Resources, Writing – review & editing*. Carlo Barnaba: *Conceptualization, Funding acquisition, Methodology, Project administration, Software, Supervision, Visualization, Writing – original draft, Writing – review & editing*.

